# Polyprotein processing defines a window of protease dependence and strand-specificity in coronavirus replication

**DOI:** 10.64898/2026.12.11.773271

**Authors:** Maximillian Erdmann, Rebekah Penrice-Randal, Leandro Xavier Neves, I’ah Donovan-Banfield, Henry Steele-Childe, Frazer J.T. Buchanan, Andrew D. Davidson, Edward Emmott

## Abstract

Coronaviruses translate the proteins required for their replication as polyproteins that are cleaved by viral proteases into functional fully- or partially-cleaved intermediates. Whether this process regulates RNA synthesis in a manner comparable to the cleavage dependence observed in alphaviruses remains unclear. Here we investigate this process for the model betacoronavirus murine hepatitis virus. Temperature-sensitive inhibition of nsp5 (Mpro) hinders cleavage at nsp5-dependent junctions at all times tested, with a more severe cleavage defect at sites known from *in vitro* studies to be ‘slow’ cleavage sites (nsp7-8, nsp8-9), as well as the nsp10-12 and nsp12-13 sites. Only early inhibition of protease activity results in defects in antisense RNA synthesis and infectious virus yield. At late times, previously assembled replication complexes continue sense RNA synthesis and infectious virus production. Coronavirus polyprotein processing therefore reveals a commitment point where functional nsp5 is required to establish functional replication complexes, but not to maintain their activity.

## Introduction

Coronaviruses (CoVs) encode RNA replication machinery in two large overlapping open reading frames (ORF1a/b), in which functional mature products (non-structural proteins, nsps) are processed by two encoded viral proteases^1^. Our current understanding of CoV RNA replication and its relationship with polyprotein processing was explored using temperature-sensitive (TS) mutants of murine hepatitis virus (MHV) ^2–9^. TS mutants have long provided fundamental insights into RNA replication mechanisms for many viruses due to the ability to transiently perturb replication kinetics by raising the temperature ^7,10–12^. For alphaviruses, exploring TS mutations has facilitated a deeper understanding of RNA replication, demonstrating that distinct polyprotein-derived precursors preferentially support different modes of RNA replication, facilitating temporal control of RNA replication via regulated proteolysis ^13^. In the model alphaviruses Sindbis and Semliki Forest virus, the polyprotein P1234 is processed into a short-lived complex of precursor P123 and nsP4 that mediates antisense RNA synthesis. Further processing of P1234 into P34 and its accumulation relative to nsP4 facilitates sense and subgenomic RNA synthesis. While cleavage at sites 1-2 and 2-3 of the P1234 polyprotein are dispensable for replication, changing cleavage at these sites alters the ratio of sense genomic to subgenomic RNA ^14–19^. As in alphaviruses, for *Orthocoronavirinae* it was proposed that large precursors mediate the synthesis of antisense RNA, with subsequent autoproteolytic processing converting the complex into smaller precursors and/or individual nsps that mediate sense RNA synthesis^18^.

One TS mutation identified in MHV nsp5, F219L, resulted in a virus unable to form new replicase-transcriptase complexes (RTCs) at the non-permissive temperature; however, RTC activity formed at permissive temperature was retained. This resulted in an arrest of functional RTCs in either RNA synthesis mode (sense or antisense), dependent on the stage of infection and prevented progression from antisense to sense RNA replication ^12,20^. This RNA replication phenotype was previously observed in alphaviruses and, to reflect their similarity, was tentatively termed ‘conversion defective’ ^21^.

Antisense RNA synthesis is highly sensitive to inhibition of translation ^22^ and viral protease activity ^23^, evidence we interpret as suggesting that the intact polyprotein does not possess replicase activity for either RNA species until some degree of proteolytic processing has occurred. Protease inhibition should not impair antisense RNA replication if the intact polyprotein mediates it, while translational inhibition should rapidly inhibit antisense synthesis ^22^. This prompted us to revisit this model, proposing that a conversion defective mutant should also be defective prior to the synthesis of antisense RNA, as a ‘proteolytic activation’ event(s) of the polyprotein is required to generate the precursor(s) mediating antisense replication.

Today, the identity of key precursor forms, details of polyprotein processing, and mechanisms connecting these to CoV replication complex activity remain poorly defined ^5,6^ ^24^. The dissection of CoV polyprotein processing has been hindered by their genetic complexity: they encode 15-16 nsps in two large polyproteins (pp1a and pp1ab) separated by a ribosomal frameshift (RFS), and addressing this with antibody-based methodologies remains challenging. Amongst the nsps are two highly conserved viral proteases: the papain-like protease (nsp3, PLP^Pro^), which cleaves junctions between nsp1–nsp4, and the main protease/3C-like protease (nsp5, M^Pro^, 3CL^Pro^), which mediates cleavage of the remaining junctions between nsp4–nsp16 ^25^. Our understanding of polyprotein processing is therefore highly relevant to developing therapeutic interventions, extending druggable targets from viral proteases to precursor intermediates and the interactions that connect them, complementing direct protease inhibitor-based therapies such as nirmatrelvir or ensitrelvir ^26,27^.

To investigate polyprotein cleavage in the context of authentic infection, we used N-terminomics: a proteomics workflow that enables specific identification of protein N-termini, including those newly generated by protease activity. We previously applied this methodology to quantitatively characterise host- and virus-mediated proteolysis in infection models, as it enables the identification of both the cleaved protein and cleavage site of interest ^28,29^. Here we complemented this work by monitoring viral sense- and antisense RNA synthesis using strand-specific reverse-transcription quantitative PCR (ssRT-qPCR) ^30,31^. With this system, we can test how polyprotein cleavage is modified under protease inhibition, and how this links to prior *in vitro* data suggesting that different cleavage sites vary in cleavage efficiency, and to RTC function throughout infection.

In this work, we show that replication of the conversion-defective TS mutant is perturbed by a shift to a non-permissive temperature early in infection (0–6 hours post-infection (hpi)), as measured by both infectious virus release and strand-specific RNA accumulation, and we directly measure nsp5-mediated cleavage at seven polyprotein junctions. These data both support and extend *in vitro* data suggesting slow cleavage within the portions of nsp7-10 and also suggest the viral RNA-dependent RNA polymerase, nsp12, may be present in precursor forms. Lastly, the impact of the TS phenotype is transient – if the intervention happens late in infection, even though new proteolytic cleavage is inhibited, replication complex activity continues, with these observations demonstrating a decoupling of the requirements for nsp5 for building and maintaining RTC activity.

## Materials and Methods

### Cell culture

Murine 17 clone 1 (17Cl1) cells ^32^ were maintained in high-glucose Dulbecco’s Minimum Essential Media (DMEM, Sigma-Aldrich) containing L-glutamine, 1 mM sodium pyruvate and 3.7 g/l sodium bicarbonate, supplemented with 5% foetal bovine serum (FBS, Gibco^TM^, ThermoFisher Scientific), 5% tryptose phosphate broth (TPB, Gibco^TM^, ThermoFisher Scientific), 1% Minimum Essential Media (MEM) non-essential amino acids (NEAA, Gibco^TM^, ThermoFisher Scientific), 1% penicillin-streptomycin (P/S, 10,000U/ml, Gibco^TM^, ThermoFisher Scientific) and 20 mM HEPES pH 7.2 – 7.6 (Corning). Baby hamster kidney cells expressing the MHV nucleocapsid (N) gene under the control of a tetracycline-inducible promoter (BHK-MN ^33^) were maintained in DMEM supplemented with 10% FBS, 1% NEAA, and 20 mM HEPES, pH 7.2–7.6. Selection was performed for three passages using 400 µg/ml G418 sulphate (Roche) and 300 µg/ml hygromycin B Gold (InvivoGen).

All cell lines were maintained at 37 °C, 5% CO_2_ in a humidified incubator. Cells were selected before cryopreservation and used for up to 20 passages after thawing. Cells were routinely tested for mycoplasma.

### Reverse Genetics

Recombinant MHV (rMHV), based on MHV strain A59, was generated using the previously described recombinant MHV inf-1 clone as a PCR template and its nucleotide sequence (GenBank accession AY700211) as the sequence reference. MHV inf-1 was originally generated using a vaccinia virus-based reverse genetics system ^33,34^. Here we assembled rMHV genomes using transformation-associated recombination (TAR) in *Saccharomyces cerevisiae,* as has been previously applied to CoVs ^35–37^. TAR assembly was performed using the GeneArt^TM^ Higher Order Genetic Assembly (Invitrogen^TM^, ThermoFisher Scientific). In short, DNA fragments sharing end-terminal homology can be seamlessly assembled into a yeast/bacterial artificial chromosome (YAC/BAC) shuttle vector. To generate and assemble YACs containing the full-length rMHV genome, overlapping cDNA fragments spanning the entire MHV A59 (MHV inf-1) genome were generated by PCR using Platinum SuperFi II 2X Master Mix (Invitrogen^TM^, ThermoFisher Scientific) and gene synthesis. Details of the cDNA fragment generation and engineered nucleotide features are shown in supplementary Tables 1-3. Assembly was performed as per the manufacturers’ recommendations using the *S. cerevisiae* strain MaV203 and pYES1L YAC/BAC shuttle vector. Individual yeast colonies were picked from selective agar (lacking tryptophan) and screened by sequencing.

YAC DNA was isolated from yeast using a modified BAC prep protocol using the NucleoBond Xtra BAC kit (Macherey-Nagel). Cells from a 1 L culture were pelleted, washed once in distilled water and then resuspended in 10 mL lyticase buffer (1 M sorbitol, 0.1 M sodium acetate, 60 mM EDTA; pH 7) with 0.75 % β-mercaptoethanol (molecular biology grade, Merck) and 250 U/ml of lyticase (Sigma-Aldrich). Following incubation at 37 °C for 1 h, yeast spheroplasts were pelleted and resuspended in 15 ml RES-BAC (containing RNase A). Cell lysis was achieved by adding 7.5 ml yeast lysis buffer (3% SDS, 60 mM EDTA) containing 200 µg/ml proteinase K (Thermo Scientific) followed by incubation at 65 °C for 20 min. The lysate was neutralised by adding 11.25 ml of 3 M potassium acetate, pH 5.5 (Invitrogen^TM^, ThermoFisher Scientific), and then incubated on ice for at least 15 min. The lysate was clarified and processed following the manufacturer’s protocol. After elution, the YAC DNA was further purified by extraction with TE-saturated phenol:chloroform pH 8 (Merck, Sigma-Aldrich), back-extraction with chloroform (ThermoFisher Scientific), followed by sodium acetate/ethanol precipitation. DNA was washed three times in 75% molecular-grade ethanol and resuspended in ultra-pure RNase/DNase-free water (Invitrogen^TM^, ThermoFisher Scientific) at 4 °C for 1–3 days.

### *In vitro* transcription (IVT)

Infectious RNA transcripts corresponding to rMHV genomes were transcribed *in vitro* using a RiboMAX™ Large Scale RNA Production System (Promega). Reactions were assembled containing 7.5 mM ATP, CTP and UTP and 1.5 mM GTP. 3’-O-Me-m7G(5ˈ)ppp(5ˈ)G RNA anti-reverse Cap Structure Analogue (NEB) was added to a final concentration of 3 mM. Approximately 5 µg of YAC was used in a 50 µl reaction. Reactions were incubated at 30 °C for 5–16 h. Uncapped RNA *in vitro* transcripts were produced using equimolar ribonucleotide ratios and incubation at 37 °C for 3 hrs. RNA was recovered by lithium chloride (Invitrogen^TM^, ThermoFisher Scientific) precipitation, washed three times in 75% molecular-grade ethanol, and resuspended in ultra-pure RNase/DNase-free water.

### Rescue of rMHV

Sub-confluent BHK-MN cells were maintained in log-phase growth, and MHV N expression induced by addition of 2.5 μg/ml doxycycline hyclate (Tokyo Chemical Industry Co., Ltd) to the culture media for 24 h. Cells were collected and prepared for electroporation using a Neon Transfection System (Invitrogen^TM^, ThermoFisher Scientific) following the manufacturer’s recommended protocol. 1×10^6^ BHK-MN cells were electroporated with 5 μg of capped rMHV *in vitro* RNA transcripts. The transfected cells were gently resuspended in pre-warmed culture media and seeded onto 50 % confluent 17Cl1 cell monolayers in T25 flasks. The 17Cl1 cells were then incubated at permissive temperatures and observed for cytopathic effect (CPE). Supernatants from cultures exhibiting CPE were harvested as passage 0 (p0) virus.

### Virus culture

To generate clonal virus populations for propagation, two plaques per rescue underwent three successive rounds of plaque purification. Plaques were allowed to form under an overlay of infection medium containing 1% low-melting-point agarose (Sigma-Aldrich) and were picked using pipette tips. Four to eight individual plaques from the third passage were expanded in confluent 17Cl1 cells in 12-well plates, and viral RNA was isolated for sequencing.

Working stocks of rMHV were generated by propagation of plaque-purified viruses (confirmed by whole-genome sequencing) in 17Cl1 cells. Sub-confluent 17Cl1 monolayers were infected at a multiplicity of infection (MOI) of 0.001 – 0.01 in MEM supplemented with 2.5% FBS, 2.5% TPB, 1 mM sodium pyruvate, 1% P/S, 1% NEAA, 1% GlutaMAX (Gibco^TM^, ThermoFisher Scientific), 20 mM molecular-grade HEPES pH 6.8 (Promega), and 1.875 g/l sodium bicarbonate (Gibco^TM^, ThermoFisher Scientific), hereafter referred to as infection media. Infected cultures were incubated at permissive temperatures (37 °C for rWT; 33 °C for rTS(sgl) and rTS(dbl)) until approximately 70% CPE was observed, after which the supernatant was collected and clarified by centrifugation. Virus was aliquoted and stored at −80 °C.

### Virus quantitation

Infectious viral titres were determined by titrating culture supernatants using a 50% tissue culture infectious dose (TCID_50_) assay. 6–12 replicate wells of subconfluent 17Cl1 cell monolayers were infected with 10-fold serial dilutions of the sample and incubated at 33 °C for 3 days. TCID_50_ assays were then scored either visually or after fixation, followed by staining with 0.1% crystal violet (Thermo Scientific). The TCID_50_ values were determined according to the Spearman & Kaerber method ^38^. TCID_50_ growth curves were assessed by two-way ANOVA with Sidak multiple-comparison tests.

### RNA isolation

Viral RNA was extracted from cell culture supernatants using TRIzol LS reagent (Invitrogen^TM^, ThermoFisher Scientific) as recommended by the manufacturer, with the addition of GlycoBlue™ Coprecipitant (Invitrogen^TM^, ThermoFisher Scientific) before isopropanol precipitation. RNA was extracted from cell monolayers for RT-qPCR analysis using the SV Total RNA Isolation Protocol (Promega) or TRIzol reagent, according to the manufacturer’s instructions.

### rMHV infection and temperature shift treatment

Sub-confluent 17Cl1 cell monolayers were infected with the indicated viruses at an MOI of 0.01-10 for 1 h at the indicated temperatures. The inoculum was removed, cells were washed, and dishes were replenished with fresh infection media. Temperature shifts (33 to 39 °C) were performed at the indicated time points, and cells were maintained for an additional 4 h before harvesting. Supernatant samples were collected for the TCID_50_ assay and were carried out at the permissive temperature (33 °C). For RNA extractions, cell culture supernatants were removed, and cells were lysed directly in RNA lysis buffer (SV Total RNA Isolation System). For protein isolation, the cell culture supernatants were removed, and cells were washed 2X in PBS before lysis in SP3 buffer (see N-terminomics).

### Plaque morphology

Confluent 17Cl1 cell monolayers were inoculated with serial dilutions of rMHV and overlaid with infection media containing 1.25 % carboxymethylcellulose (Merck, Sigma-Aldrich). Plaques were allowed to develop for 3 days, then fixed with a final concentration of 4 % formaldehyde. Plaques were visualised by staining with 0.1 % crystal violet. The diameter of plaques was determined by image analysis using Fiji ^39^.

### Bioinformatics and data visualisation

High-accuracy basecalling and demultiplexing, requiring barcodes at both ends, was performed using Guppy. Downstream analysis was performed with epi2me-labs/wf-artic (https://github.com/epi2me-labs/wf-artic). Consensus-level mutations were visualised with snipit ^40^ following multiple sequence alignment with MAFFT ^41^. LoFreq ^40^ was used to assess the allele frequency of intrahost Single Nucleotide Variations (iSNVs), which were visualised in R. LoFreq ^40^ was used to assess the allele frequency of intrahost Single Nucleotide Variations (iSNVs), which were visualised in R.

### Strand-specific RT-qPCR (ssRT-qPCR)

pUC57 plasmids containing genome and antigenome sequences of MHV preceded by a T7 promoter were ordered from GenScript (Supplementary Table 4). RNA standards were produced using *in vitro* transcription as described above, then DNase-treated and precipitated with lithium chloride. Purified IVTs were quantified and normalised using a NanoDrop 2000 (ThermoFisher Scientific). Reverse transcription (RT) reactions followed previous conditions used for strand-specific qPCR ^30^. In the RT reaction, 10^12^ copies of each standard and a normalised amount of total RNA were mixed with 50 nM of gene-specific primer (GSP), which was used for each target (Supplementary Table 5); MHVposRT and MHVnegRT were added alongside 5 µM dNTPs, denatured at 95 °C for 5 min, then immediately transferred to ice, where the RT buffer and RNase OUT (Invitrogen^TM^, ThermoFisher Scientific) were added. RNA was incubated at 60 °C for 2 min, then 0.5 μl of Maxima H-minus reverse transcriptase (Invitrogen^TM^, ThermoFisher Scientific) was added, and the reaction was incubated at 65 °C for 30 min. The RT reaction was heat-inactivated at 85 °C for 5 min, and the cDNA was diluted 1:100 in nuclease-free water. cDNA from the RNA standards was serially diluted in yeast RNA (10 ng / μl, Ambion, ThermoFisher Scientific) to make the standard curve (Supplementary Figure 1).

For qPCR, GSP (Supplementary Table 6) at the specified concentrations were used with 2X PrimeTime Gene Expression Master Mix (IDT) and probes (Supplementary Table 5). qPCR was performed on a Bio-Rad OPUS 96, and data were imported into CFX Maestro (Bio-Rad), then exported to CSV files for analysis and visualisation in RStudio. The limit of detection (LOD) was calculated using the lm() function in R, and the slope of each standard curve was extracted from the fitted model coefficients; residual standard deviation was obtained from the model summary and used as a measure of assay variability around the fitted line to estimate the assay LOD per plate. Data points below the estimated LOD were filtered out. Statistical analysis was assessed by two-way ANOVA with Sidak multiple-comparison tests.

### Sequencing

Primers tiling the MHV genome (AY700211) were designed using primalScheme, to produce 400 bp amplicons ^42^. Primers were synthesised by IDT. Oxford Nanopore Technologies (ONT) libraries for MHV sequencing were made according to the ARCTIC SARS-CoV-2 sequencing protocol v4 using the Native Barcoding Kit 96 V14 (SQK-NBD114.96, Oxford Nanopore Technologies) and sequenced on a FLO-MIN114 flow cell (Oxford Nanopore Technologies) ^43^.

### N-terminomics

N-terminomics was performed using a modified HUNTER protocol ^44^ which incorporates TMTpro labelling and multiple proteases used in parallel digestion reactions, as previously described ^28,29^. Briefly, cells were heated to 95 °C for 10 min in SP3 lysis buffer (100 mM HEPES, pH 8.0, containing 1 % (w/v) SDS (Fisher Scientific), 1% (v/v) IGEPAL CA-630 (Sigma-Aldrich), 2X HALT Protease Inhibitor Cocktail (Thermo Fisher Scientific). Lysates were treated with 1.25 units/µL Benzonase Nuclease (Sigma-Aldrich) at 37 °C for 15 min, and protein concentration was determined using the Pierce BCA Protein Assay Kit (Thermo Fisher Scientific), following the manufacturer’s microplate protocol. Next, 100 µg aliquots were treated with 4 mM dithiothreitol (DTT), 60 °C, 10 min, followed by 14 mM iodoacetamide (IAM), 21 °C, 30 min for cysteine reduction/alkylation, respectively before finally quenching excess IAM with 3 mM DTT. Samples were cleaned up using Sera-Mag^TM^ Carboxylate-Modified Magnetic Beads (Cytiva, Marlborough, MA, USA), as per the SP3 protocol described elsewhere ^45^. Beads were then resuspended in 80 µl of 4 M guanidine hydrochloride in 250 mM HEPES pH 8.0 containing 10 mM TCEP-HCl (Tris-(2-carboxyethyl)phosphine hydrochloride), followed by 2 min water-bath sonication and agitation at 1,300 rpm, 21 °C, 30 min, 21 °C to re-solubilise proteins. TMTpro tags – 0.5 mg per sample – were solubilised by sequential addition of 20 µl anhydrous acetonitrile (MeCN) and 100 µl of anhydrous dimethyl sulfoxide (DMSO), then immediately mixed with samples and incubated at 21 °C, 1,300 rpm, for 1.5 h. Allocation of TMTpro channels to samples was randomised using the function sample() in R. TMTpro was quenched with 0.4 % (w/v) hydroxylamine for 45 min, and TMTpro-labelled samples were pooled together. After another SP3 clean-up (as described before), the sample multiplex was split into 4 microtubes for parallel digestion. Three of these were solubilised in 200 mM HEPES pH 8.0 and incubated overnight, 1,300 rpm, 37 °C, with MS-Grade trypsin (Promega), AspN (Promega) and TLCK-treated chymotrypsin (Thermo Scientific), whereas the fourth sample was solubilised in 32 mM HCl and incubated for 2 h, 1,300 rpm, 37 °C, with ProAlanase (Promega). All proteases were used at a 1:30 (w/w) enzyme-to-protein ratio. Digests were centrifuged at 15,000× g for 10 min, placed in a magnetic rack, and the supernatants recovered.

From each digest, a 30-µg aliquot was vacuum-dried and stored at −80 °C for total proteome analysis, and the remainder was processed for N-terminal enrichment. ProAlanase digest was adjusted to pH 8.0 with 500 mM HEPES pH 8.0 stock (200 mM HEPES final concentration), and then 30 mM sodium cyanoborohydride, ethanol (40% (v/v) final concentration, and undecanal at a 1:40 (w/w) peptide-to-undecanal ratio were added to all digests. The samples were vortexed and sonicated in a water bath for 2 min, then incubated at 37 °C at 1,300 rpm for 1 h. Next, samples were acidified to 0.5% v/v TFA and individually loaded onto BioPureSPN Macro PROTO300 C18 columns (Higgins Analytical, Inc.) pre-equilibrated in 0.1% TFA in 40 % ethanol. The flow-through containing enriched N-terminal-derived peptides was collected, vacuum-dried, desalted using Sep-Pak 50 mg cartridges (Waters), and then vacuum-dried and stored at –80 °C until off-line fractionation.

Both the enriched N-termini fraction and the total proteome digest were off-line fractionated by basic reversed-phase (bRP) liquid chromatography. Briefly, peptides were loaded in a nanoAcquity UPLC (Waters Corporation, Milford, USA) equipped with a nanoEase M/Z CSH C18 130 Å 1.7µm, 300 µm × 150 mm column. Peptides were resolved using a 4 µl/min flow rate over a 50 min linear gradient (3-45% B), followed by 10 min regeneration (99% B) and 10 min equilibration (3% B). Buffers A and B were H_2_O + 10 mM NH_4_OH, pH 10, and 90% MeCN + 10 mM NH_4_OH, pH 10, respectively. One-minute fractions were collected for 5–65 min and concatenated into 12 fractions (1:13:24…) using a SunChrom Micro Fraction Collector. bRP fractions were analysed using the EVOSEP One (Evosep Biosystems, Denmark) equipped with an EASY-Spray C18 2 µm, 150 µm x 150 mm column, 45 °C, using either 30 SPD or 15 SPD methods for the enriched N-termini or total proteome fractions, respectively. Eluting peptides were analysed using an Exploris 480 mass spectrometer (Thermo Scientific, Bremen, Germany) operating in positive polarity and data-dependent acquisition (DDA) mode. Survey scans were acquired at a resolution of 120,000 at 200 *m*/*z* over a 350–2000 *m*/*z* window. Within a 1.5 sec cycle, the most abundant precursor ions with charge states +2 to +5 were isolated within a 0.7 *m*/*z* window and activated via HCD with an NCE of 34%. MS/MS spectra were acquired at 60,000 resolution, and 110 *m*/*z* as first mass. Maximum injection times were set to auto, AGC targets set to 300% (MS1) and 200% (MS/MS). Dynamic exclusion of 30 sec was enabled.

Spectral data were analysed using FragPipe v23.1 with the integrated tools MSFragger v4.3, IonQuant v1.11, Philosopher v5.1 and TMT-Integrator v6.1. Database search was performed against UniProt’s *Mus musculus* reference proteome (UP000000589; one protein per gene; 21,764 entries; downloaded 03/09/2025) and our in-house rMHV proteome (14 entries). The TMTpro workflow was selected and modified for N-terminomics analysis. For the enriched N-termini fraction, enzyme specificity was either set to trypsin_r (P1 = R, P1’ ≠ P), up to 1 missed cleavage (MC); or chymotrypsin (P1 = FLWYM, P1’≠ P), up to 2 MC; AspN (P1’ = DE), up to 3 MC; and ProAlanase (P1 = PA), up to 3 MC. Digestion mode was set to “semi-specific”; variable modifications included acetylation (protein N-term), oxidation (Met), TMTpro, and Gln/Glu to pyroglutamate (peptide N-term). Carbamidomethylation (Cys) and TMTpro (Lys) were set as fixed modifications. For total proteome analysis, settings were similar to the enriched N-term, except for the absence of Gln/Glu-to-pyroglutamate (peptide N-term). Data were filtered at 1% FDR at the PSM, peptide, and protein levels. Fragpipe output files were processed in RStudio v2024.12.1 using R 4.6.0 for relative quantification of polyprotein cleavage sites and structural/non-structural viral proteins.

## Data availability

Scripts for data analysis are available on GitHub: https://github.com/emmottlab/mhv_ts_mutants and https://github.com/emmottlab/tsMHV_2026_proteomics. Sequencing data are deposited in SRA under accession number PRJNA1511952. The mass spectrometry proteomics data have been deposited to the ProteomeXchange Consortium *via* the PRIDE partner repository ^46^ with the dataset identifier PXD083914 (N-terminomics).

PRIDE reviewer account: Project accession: PXD083914 Token: hGKGHBTybTf5

## Results

### Generation of recombinant wild-type and temperature-sensitive MHV

To investigate the temporal cleavage events of MHV pp1a and pp1ab throughout infection, we generated a wild-type (rWT) and two temperature-sensitive (rTS) rMHV mutants, containing an amino acid substitution of phenylalanine (F) for leucine (L) at codon 219 in the main protease nsp5 (nsp5:F219L). We introduced the nsp5:F219L substitution by changing the F codon 219 (U10864, U10865, U10866) to L through one (U10864C) or two-nucleotide (U10864C, U10866G) changes, generating rTS(sgl) and rTS(dbl), respectively. The single-nucleotide mutation U10864C has previously been identified as conferring a conversion-defective TS phenotype ^12,20^. To confirm the TS phenotype, the efficiency of plating (EOP) of rWT, rTS(sgl) and rTS(dbl) were compared by calculating the ratio of titres at high temperatures (37 °C or 39 °C) relative to the permissive temperature of 33 °C, with a TS viral phenotype defined in the literature ^20,47^ as having an EOP < 10^-4^. Both rTS(sgl) and rTS(dbl) showed an EOP < 10^-4^ at 37 °C and 39 °C, with rTS(dbl) showing a lower EOP than rTS(sgl) at both temperatures (Supplementary Figure 2A). Additionally, at 33 °C, all rMHVs formed plaques of comparable size (Supplementary Figure 2B-C).

### rTS(dbl) is phenotypically stable at non-permissive temperatures

Viral replication of rWT, rTS(sgl) and rTS(dbl) was compared at 33 °C, 37 °C and 39 °C to characterise the TS phenotype conferred by nsp5:F219L (Figure 1A). At the permissive temperature of 33 °C, we observed no significant replicative differences among the three rMHVs, with all viruses reaching comparable peak titres at 24 hpi (MOI 10) or 48 hpi (MOI 0.01). At 37 °C, replication of the nsp5:F219L mutants rTS(sgl) and rTS(dbl) was significantly attenuated relative to rWT; however, at MOI 10, they reached peak titres comparable to rWT by the experimental endpoint. No significant differences in replication between the rTS viruses were observed at 37 °C. At 39 °C, TS viruses were more attenuated, with both nsp5:F219L rMHVs replicating at or below the limit of detection at low MOI. At high MOI, rTS(sgl) recovered replication after an initial lag period, reaching peak titres comparable to rWT at the experimental endpoint. Unlike rTS(sgl), rTS(dbl) remained attenuated at 39 °C, suggesting reversion of the single nucleotide change introduced in rTS(sgl).

**Figure 1.**
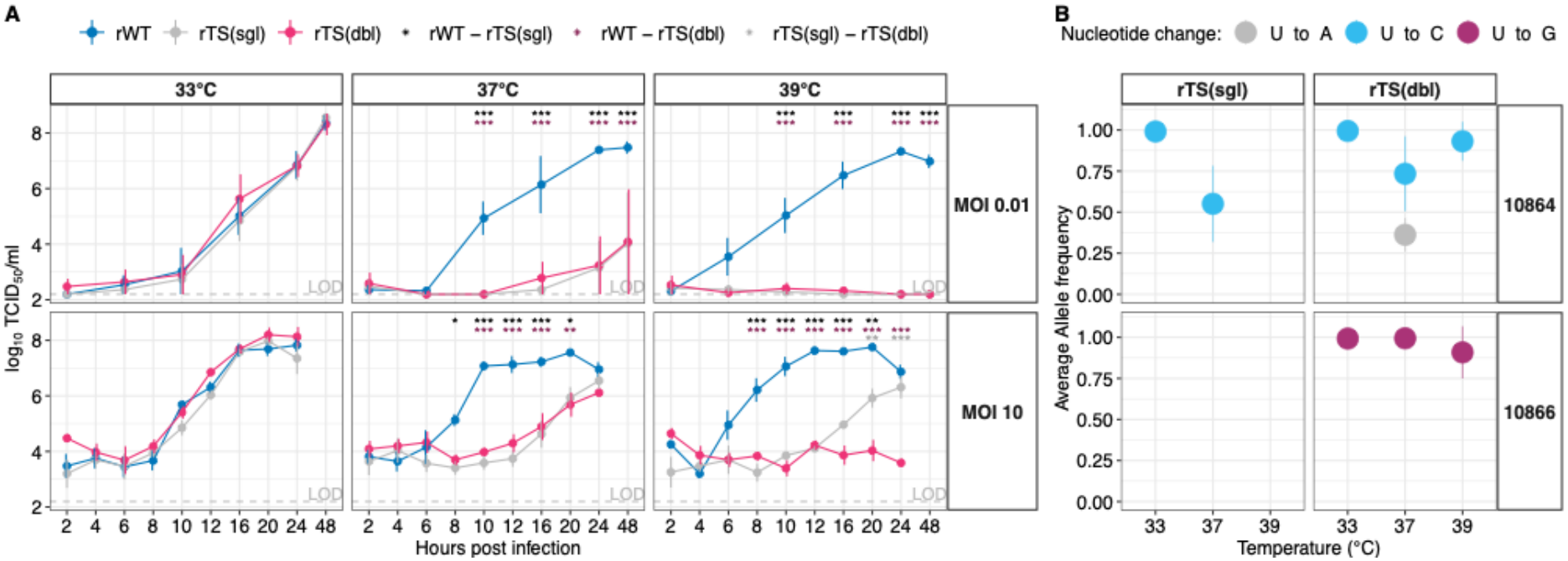
Characterisation of rWT, rTS(sgl) and rTS(dbl). A) Replication kinetics of the indicated rMHV. 17Cl1 cell monolayers were infected with the indicated rMHV at an MOI of 0.01 or 10. Infections were performed and maintained at the indicated temperatures. At the indicated times post-infection, culture supernatants were collected, and infectious viral titres determined by TCID_50_ assay at 33 °C. Graphs show the mean and standard deviation (n = 3 biological replicates). Statistical testing was performed using a Two-way ANOVA with Sidak multiple comparisons. Significance of p < 0.05 is denoted by *; p < 0.01 by **; p < 0.001 by ***. B) Viral RNA from the experimental endpoint (24 hpi) at MOI 10 were sequenced using our in-house ONT amplicon sequencing pipeline. LoFreq analysis was performed to assess the frequency of the introduced mutation(s) at each temperature, plotting the average frequency and standard deviation for each observed nucleotide change.

To determine whether the observed recovery in replication for rTS(sgl) at 39 °C, and both rTS(dbl) and rTS(sgl) at 37 °C, was due to reversion at the introduced nucleotide changes, viral RNA from infections at MOI 10 were analysed by amplicon sequencing (Figure 1B). Both viruses retained the desired nucleotide changes (U10864C and/or U10866G) at allele frequencies (AF) > 0.99 at the permissive temperature (33 °C). At 37 °C, rTS(sgl) showed an AF of 0.55 at the altered nucleotide site U10864C across replicates, indicating substantial true reversion. At 39 °C, rTS(sgl) showed no variation from the wild-type sequence, indicating complete reversion. In comparison, at 37 °C, rTS(dbl) showed a mixed population at the altered position U10864C. The average AF of U10864C was reduced to 0.73, and U10864A emerged (in two of three replicates) at 0.36. This corresponds to an amino acid substitution at codon 219, from the introduced L (CUG) to methionine (AUG). At 39 °C, the introduced U10864C mutation was maintained at AF 0.93. The second nucleotide mutation, U10866G, remained stable at 33 °C, 37 °C, and 39 °C, with AF ranging from 0.91 to 0.99. No variation was observed at position U10865 in codon 219 for either rTS(sgl) or rTS(dbl).

Because no differential replicative phenotypes were identified between rTS(sgl) and rTS(dbl) at MOI 0.01, nsp5:F219L likely conferred the TS phenotype alone. The introduced nucleotide change U10864C was genetically unstable and completely reverted to the WT sequence in rTS(sgl), explaining the divergent replication phenotypes between rTS(sgl) and rTS(dbl) at MOI 10. While rTS(dbl) also showed genetic instability at U10864C, the U10866G change within the codon stabilised its phenotype at 39 °C. Therefore, we performed subsequent experiments only with rTS(dbl), hereafter referred to simply as rTS.

### TS mutants have distinct cleavage profiles

Autoproteolytic processing of viral polyproteins has been identified as a regulator of the switch from antisense to sense RNA synthesis in alphaviruses ^14–16^. Mutants defective in this step are termed ‘conversion defective’ ^21^. A similar phenotype has previously been described for MHV nsp5:F219L, in which a shift to the non-permissive temperature prevents the transition from antisense to sense RNA synthesis, consistent with a defect in polyprotein processing ^6,20^. To assess polyprotein processing during MHV infection, we focused on the approximate duration of one replication cycle at 33 °C (∼8 hrs ^12,22^, Figure 1A). We disrupted polyprotein processing every two hours by shifting matched rWT- or rTS-infected cultures to the non-permissive temperature of 39 °C and collected supernatants and total RNA after an additional 4 hours of incubation. We indicate hours post-infection (hpi), rather than intervention time plus 4 hours, on visualisations because it better reflects replication at the point of perturbation (Figure 2). We additionally collected protein lysates for N-terminomic analysis midway (4 hpi) and at the end (8 hpi) of our experiment.

**Figure 2.**
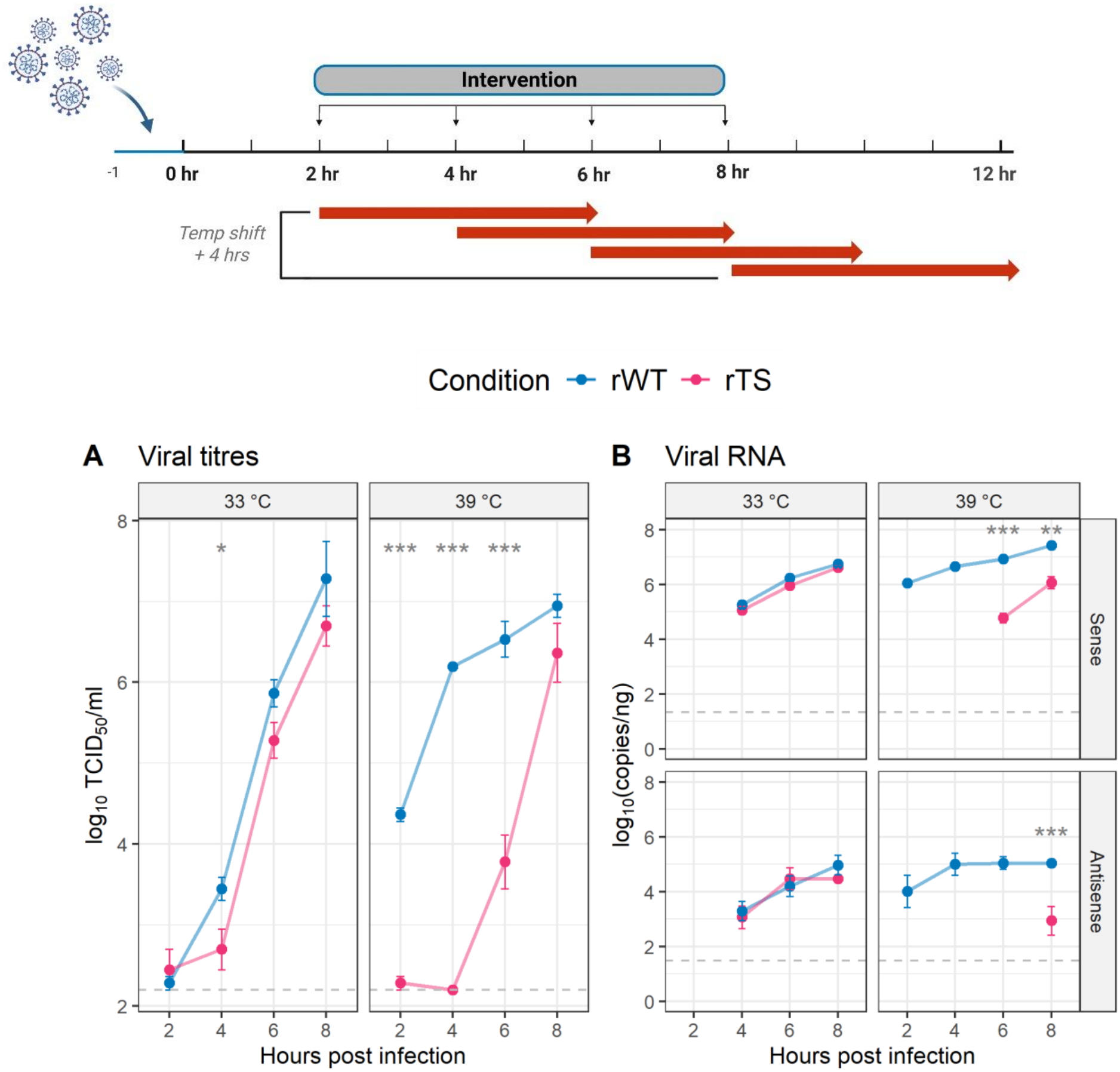
Sub-confluent layers of 17Cl1 cells were infected with the indicated rMHV at an MOI of 10. Infections were maintained at 33 °C until intervention (0, 2, 4, 6, 8 hpi). Cells were incubated for a further 4 h at either 33 °C or 39 °C. A) Viral titres of rTS and rWT were determined by TCID_50_ assay at 33 °C. The graph shows the mean and standard deviation (n = 3 biological replicates). The dashed line indicates the LOD. B) Analysis of sense and antisense RNA replication. RNA was extracted, and cDNA was generated using uniquely sequence-tagged primers targeting sense and antisense genomes. qPCR for the genome and antigenome was performed with a primer complementary to the tag and a gene-specific primer in a probe-based multiplex qPCR assay. Graphs show the mean and standard error of the mean for viral sense/antisense genome copies (n = 3), determined using a genome/antigenome standard curve. The dashed lines indicate the LOD. Statistical testing was performed using a Two-way ANOVA with Sidak multiple comparisons. Significance of p < 0.05 is denoted by *; p < 0.01 by **; p < 0.001 by ***.

At 33 °C, rWT and rTS demonstrated comparable kinetics of infectious virus production and RNA abundance (Figure 2A-B). Viral titres increased from 4 hpi; however, rTS showed marginally lower titres at 4 hpi (Figure 2A). Sense and antisense RNA abundance of rWT and rTS at 33 °C were consistent and could be quantified from 4 hpi, coinciding with the initial virus release detected (Figure 2B). Shifting to 39 °C increased rWT replication, with higher viral titres detected from 2 hpi, while rTS titres did not increase until 6 hpi and remained significantly lower than rWT. No growth defect was observed for rTS when the temperature shift occurred at 8 hpi (Figure 2A). Overall, the ssRT-qPCR data closely matched the virus titration results (Figure 2B). rWT replication also increased at the RNA level, with both strands detected from 2 hpi onward. In contrast, rTS failed to accumulate detectable sense RNA until 6 hpi and antisense until 8 hpi. The accumulation defect in both strands was less pronounced at 8 hpi but remained significant. Overall, these data align closely with the titration data (Figure 2A).

To link the TS replication phenotype to nsp5-mediated viral polyprotein processing, we analysed virus-derived polyprotein cleavage products using N-terminomics at 4 and 8 hpi (Figure 3). With this approach, we identified seven peptides mapping to known nsp3- and nsp5-mediated cleavage sites in the polyprotein (Figure 3A). Six of these cleavage sites matched the consensus cleavage motif of nsp5 (P2 = F/L, P1 = Q, and P1’ = S/A/N) (Figure 3C) ^48^. One additional cleavage corresponded to the nsp1-2 cleavage site (P1 = G), mediated by nsp3 (Figure 3A). Notably, the motifs experimentally detected by N-terminomics (Figure 3C; top) exhibited a similar positional alignment of amino acids found across all nsp5 processing sites in the polyproteins (Figure 3C; bottom) ^48^. We found that the normalised levels of polyprotein neo-N-termini (*i.e.,* peptide sequences generated upon cleavage of nsp junctions) were mostly comparable between rWT and rTS when infections were maintained at the permissive temperature (33 °C), with minor but significant increases in cleavage at the nsp8-9 and nsp9-10 sites for the rTS mutant (Figure 3B). This indicated that nsp5:F219L does not produce large-scale alterations in the nsp5-mediated processing pattern of the polyprotein between rWT and rTS that affect replication at the permissive temperature.

**Figure 3.**
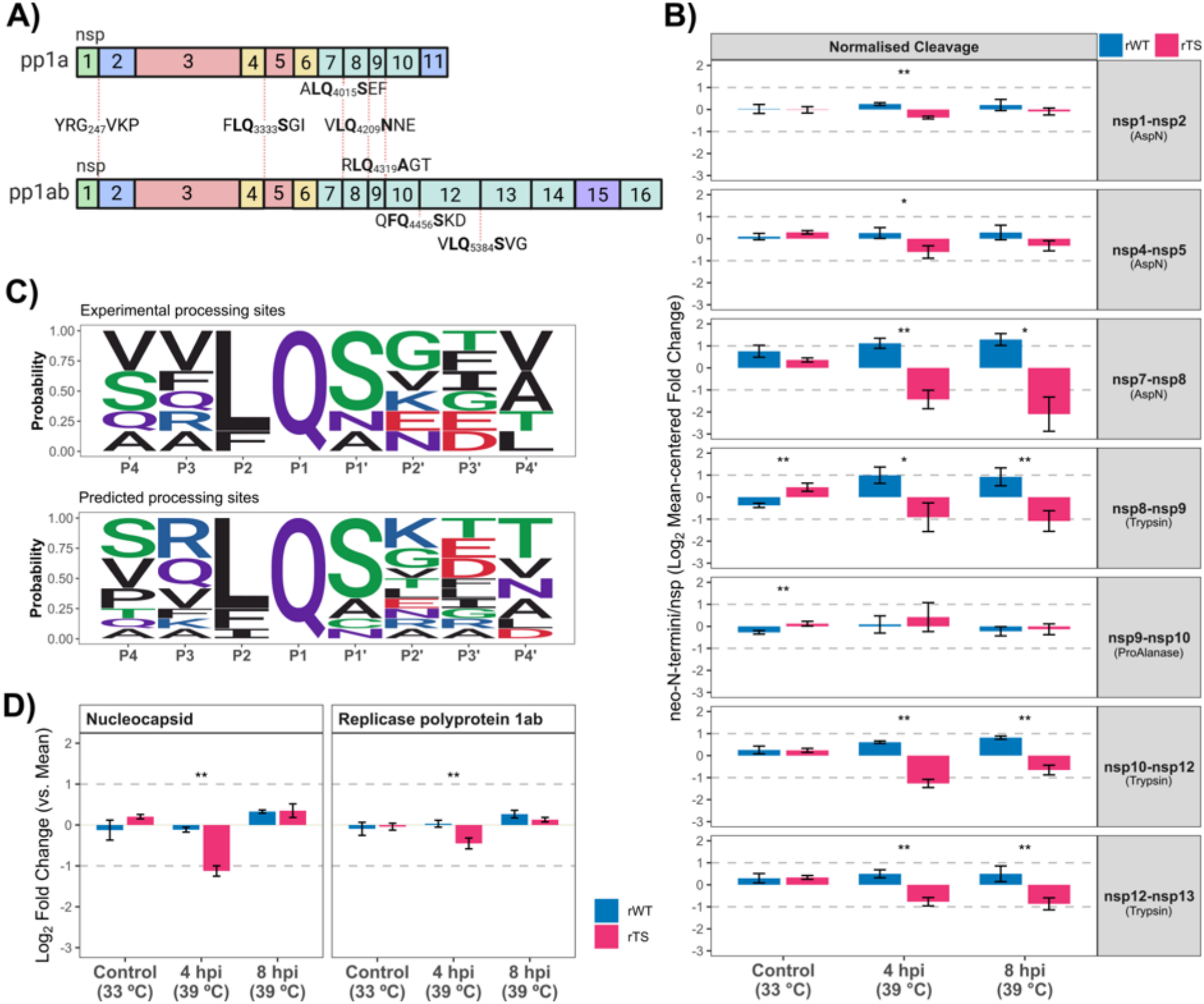
Effect of temperature-shift on replication of rWT and rTS MHV evaluated by proteomics. A) Diagram showing viral polyproteins pp1a and pp1ab with the cleavage sites (neo-N-termini) detected by N-terminomics indicated by a dotted red line, plus P3-P3’ flanking residues and the number of the cleaved amino acid. ^1^ B) Relative changes in abundance of cleaved neo-N-termini normalised to its parent nsp abundance to account for changes in translation and turnover rates. Trypsin, AspN and ProAlanase names indicate which protease preparation the neo-N-termini identifications are derived from. C) Sequence logos of nsp5 cleavage motifs with cut position indicated as P1 (Schechter and Berger nomenclature). Positional probability was determined using either 6 experimentally detected neo-N-termini (top) or known polyprotein sites cleaved by nsp5 (bottom). Amino acids matching nsp5 cleavage consensus (P2 = L, F; P1 = Q; P1’ = S, A, N) in bold ^1^. D) Relative changes in abundance of N and pp1ab measured mass spectrometry in the unenriched total proteome fraction, excluding proteolytic processed peptides. Statistical analysis was performed using the Student’s t-test, with significance thresholds at p < 0.05 denoted by *, p < 0.01 denoted by **.

Nsp5-mediated viral polyprotein cleavage in rTS-infected cells was greatly diminished relative to rWT after the shift to the non-permissive temperature. Minor differences in cleavage were observed at the nsp9-10 and nsp4-5 cleavage sites. The most extreme differences upon the shift to the non-permissive temperature were observed at sites identified as ‘slow’ cleavage in *in vitro* studies (e.g., nsp7-8, nsp8-9), but an intermediate cleavage defect was also observed at the nsp10-12 and nsp12-13 cleavage sites (Figure 3B). This contrasts with viral titration and ssRT-qPCR data, which distinguished the viruses by replication phenotype at 4 hpi but not at 8 hpi (Figure 3B/C). Consistent with the viral titration and ssRT-qPCR data, overall protein levels (*i.e.*, all peptides mapped to a protein in unenriched total proteome samples, excluding proteolytic cleavage products) of pp1ab and the nucleocapsid protein showed a reduction at 4 hpi only but were comparable at 8 hpi (Figure 3D). We observed similar patterns for all structural and accessory proteins quantified by mass spectrometry (Figure S3), as well as nucleoprotein levels, which we additionally validated by immunoblot (Figure S4). This observation demonstrates uncoupling of RTC activity and polyprotein processing late in the replication cycle.

Additionally, in this dataset, we observed a minor decrease in cleavage at the nsp1-2 junction in response to the temperature shift; however, this occurred only in rTS-infected cells, not rWT-infected cells (Figure 3B). As this site is processed by nsp3, this difference could be explained by reduced levels of sense RNA for rTS at this time point (Figure 3B), from which pp1a/pp1ab are translated. However, while statistically significant, the magnitude of this change was <0.5 Log_2_ fold-change. To minimise the influence of polyprotein abundance, we normalised all neo-N-terminal peptides to their parent nsp. Notably, the reduction in neo-N-termini abundance at the non-permissive temperature was more pronounced before normalisation (Figure S5), confirming that neo-N-termini measurements are intrinsically dependent on protein abundance and that normalisation can partially correct this effect (Figure S5). Furthermore, two functional cleavage sites have been described in MHV for the nsp7-8 junction (VLQ↓ALQ↓SE), which were capable of functionally compensating for each other ^49^. In our data, we only identified cleavage at the downstream VLQALQ↓SEF site.

When polyprotein cleavage was perturbed late in infection, we observed no effects on viral titres or protein synthesis, and only minor effects on RNA replication. This suggests nsp5-mediated processing is required to establish functional RTCs, but once established, complexes maintain viral RNA synthesis without continued production and processing of new replicase polyproteins (during our observation period). This is consistent with the model developed for the alphaviruses and a strand-switch conversion model, in which proteolysis is necessary to convert RTCs from one RNA synthesis mode (antisense) to another (sense)^14–16,20,50^.

## Discussion

The MHV nsp5:F219L TS mutant ^20^ induces defects in polyprotein cleavage at the non-permissive temperatures. These defects are most striking at known ‘slow’ cleavage sites such as nsp7-8 and nsp8-9, but also at nsp10-12 and nsp12-13, suggesting that the polymerase (nsp12) itself may be contained within stable precursor(s). These defects in polyprotein cleavage occur alongside defects in production of infectious virus ^6,7,51^ and RNA synthesis, especially antisense RNA synthesis early post-infection; however, if induced late, the defect in polyprotein processing is decoupled from infectious virus production and RNA synthesis. This closely resembles phenotypes observed in alphavirus protease mutants, in which temporal polyprotein processing is known to orchestrate and control antisense RNA synthesis, followed by an irreversible proteolytic switch to sense RNA replication ^14–17^.

To investigate this mutant, we generated infectious clones of MHV containing single and double substitutions to achieve the F219L amino acid change in nsp5 ^12,20^. To confirm temperature sensitivity, we assessed growth kinetics at 33, 37, and 39 °C. The TS phenotype was confirmed; however, rTS(sgl) recovered replication at 39 °C at high MOI. Sequencing confirmed complete reversion to WT in rTS(sgl); partial reversion was also observed at this site in rTS(dbl) at 37 °C; however, at 39 °C, it showed limited sequence diversity. This reinforces the need to validate viral sequence identity in experiments that rely on a genotype change, as coronaviruses can exhibit rapid consensus-level changes in cell culture and animal models ^52,53^.

After confirming the TS phenotype, we performed temperature-shift assays to transiently perturb nsp5 and determine whether viral replication was affected at different stages of the replication cycle. We observed reduced antisense RNA accumulation in rTS-infected cells by strand-specific RT-qPCR, accompanied by abrogated nsp5-mediated cleavage, when we shifted infected cultures at 4 hpi. While RNA replication was recovering in cultures shifted at 8 hpi, nsp5-mediated cleavage was abrogated regardless. This suggested that RTC activity was maintained despite the loss of nsp5-mediated polyprotein processing, consistent with the reported phenotype of the nsp5:F219L mutant ^50^ and with the precursor-driven model of strand-switch conversion established for the alphaviruses ^14–17^.

In the alphavirus model, protease activity is necessary to establish RTCs; conversion from one synthesis mode (antisense) to another (sense replication) requires RTC activity but not once formed ^13^. This aligns with our observations when rTS-infected cells were shifted to non-permissive temperatures at 4 hpi. Ultimately, these data show that ongoing RTC activity, particularly sense RNA synthesis in a single-step replication experiment, decouples from the need for continued protease activity after a given commitment point (conversion).

Through N-terminomics, we identified direct cleavage at the sites defined in the literature for nsp1-2, nsp4-5, nsp7-8, nsp8-9, nsp9-10, nsp10-12, and nsp12-13 ^48,54,55^. This was of particular interest as two functional cleavage sites are described for the nsp7-8 junction in MHV A59 (VLQ↓ALQ and ALQ↓SEF) ^49^. Cleavage was only identified at the downstream ALQ↓SEF site. This suggests that even if both cleavage events occur, the downstream cleavage site is likely preferred in our system, or consecutive N-terminal trimming by nsp5 leads to an overrepresentation of cleavage at the second site. Mutational analysis by others showed that while ablation of either nsp7-8 cleavage site was tolerated, simultaneous mutation of both nsp7-8 cleavage sites resulted in non-viability ^49^. We speculate that this reflects functional redundancy of an important cleavage site; that certain strains prefer one over the other; or that both have functional biological relevance, as they could alter nsp7 and nsp8 interactions based on the N-/C-termini generated. In related betacoronaviruses, e.g., SARS-CoV and SARS-CoV-2, only the upstream cleavage motif is present ^48^, which we did not detect as cleaved in our system.

Furthermore, we unambiguously identified all the cleavage sites described above using peptides unique to their respective cleavage junctions. This is particularly important for the nsp10–11 and nsp10–12 junctions, as nsp11 and nsp12 share the first eight amino acids of their N-terminal sequences. Consequently, confidently distinguishing between pp1a (nsp10–11) and pp1ab (nsp10–12) cleavage requires peptide evidence beyond this shared eight-amino-acid region, where the sequences diverge. In our analysis, we supported this distinction by identifying the 9-mer peptide SKDTNFLNR, which is exclusive to nsp12 and therefore provides specific evidence for the nsp10–12 cleavage event.

Different nsp junctions are affected differentially when nsp5 activity is perturbed, with some more sensitive (e.g., nsp7-8, nsp8-9) and others less sensitive (e.g., nsp4-5, nsp9-10), based on the amplitude of changes observed ^56^. Recombinant protease assays evaluating nsp5-mediated cleavage by FRET reporters suggested that SARS-CoV-2 nsp5 affinity for each polyprotein junction was relatively comparable, while cleavage kinetics varied significantly across the junctions ^57^. Notably, cleavage between nsp4-5 and nsp15-16 was the fastest, while nsp6-7, nsp8-9, and nsp9-10 showed the slowest cleavage rates ^57,58^. However, short cleavage-site-containing peptides lack stable structural conformation, and while helpful, they may not capture the structural constraints of the native polyprotein contributing to differences in cleavage kinetics observed in infection models. Likewise, sequence differences between MHV and SARS-CoV-2 at these sites exist; however, the general processing pattern of nsp junctions across the α- and β-CoVs is believed to be reasonably conserved ^59^. Our infection-based N-terminomics data support a model in which cleavage rate, or timing, of individual cleavage sites determines sensitivity to nsp5 perturbation. Early-processing junctions, such as nsp4-5 and nsp9-10, with very rapid cleavage kinetics in *in vitro* assays, are largely cleaved before the 4 and 8 hpi intervention points and therefore show little quantitative change. In contrast, junctions processed later remain susceptible to altered cleavage trajectories following nsp5 perturbation, hence pointing to nsp7-8, nsp8-9, nsp10-12, and nsp12-13 as slower/intermediate processing events. The latter two in particular are novel, as *in vitro* studies on the polyprotein have primarily focused on the nsp7-10/11 region ^59^.

The differing levels of cleavage we observed are suggestive of several scenarios for how coronaviruses use temporally regulated polyprotein proteolysis to control and orchestrate viral RNA replication. The first scenario considers differential cleavage kinetics of individual polyprotein cleavage sites, which differ primarily based on their amino acid sequence (cleavage motif). The second scenario relies more on structural recognition/accessibility, imposing a distinct cleavage ‘order’ in which structurally accessible sites are processed early, allowing conformational changes necessary to process once-inaccessible sites. These are likely not mutually exclusive; for example, kinetics may determine the processing order of equally accessible sites. At this time, we do not have sufficient data to distinguish between these scenarios in the context of viral infection in cells, and further work will be needed to determine the authentic cleavage hierarchy. Protein modelling suggests nsp5 itself is structurally constrained by its location within the polyprotein, suggesting that cis-cleavage of nsp4-5 and nsp5-6 junctions is unlikely and is instead mediated by cleavage in trans ^60^. Additionally, monomeric nsp5 is significantly less active than dimeric nsp5 because dimerisation stabilises the oxyanion hole and substrate-binding pocket ^61^, further suggesting that dimerisation between nsp5-containing precursors could release mature dimeric nsp5.

The nsp5:F219L mutation lies within the C-terminal domain III of nsp5, a region unique to CoV nsp5 relative to other 3C-proteases ^62^, implicated in dimer stability as well as long-range allosteric interaction that can influence catalytic efficiency ^63^ . Structural modelling suggests that F219 (WT) and L219 (TS) occupy virtually identical positions and retain an almost identical set of neighbouring residues within 4.5 Å (Figure S6A). Consistent with the conservative substitution, the predicted WT and TS structures showed minimal structural differences (RMSD = 0.286 Å). However, replacing the aromatic phenylalanine side chain with leucine reduced the local hydrophobic interaction network surrounding residue 219, with the number of neighbouring side-chain atoms within 4.5 Å decreasing from 23 in WT to 15 in TS (Figure S6B). Despite none of the close neighbours being directly implicated in the dimer interface (N-terminal finger, E290, R298) ^64^ or interdomain loop (IDL; P184 through Y198) ^65^, we conjecture that the reduced hydrophobic packing around residue 219 destabilises the local structure at elevated temperatures, potentially cascading instability to secondary domains (e.g., the dimer interface and IDL), contributing to the TS phenotype. Thermodynamic stability analysis (DynaMut2) predicted that the mutation substantially decreases protein stability (ΔΔG = −1.54 kcal/mol).

Several limitations of this study warrant acknowledgement. For example, we measured in a single cell line infected at high multiplicity, and the temperature shift is a global perturbation that affects host processes as well as viral protease activity. N-terminomics reports neo-N-termini in the bulk population and therefore cannot assign a given precursor to a given replication complex, nor establish whether the precursors we detect are the species actually engaged in RNA synthesis; resolving which precursors are actively engaged in RNA synthesis will require approaches that combine cleavage-state measurement with spatial or complex-level resolution. Finally, while MHV is a useful and accepted model for coronaviruses, some sequence diversity exists among *Orthocoronavirinae* at the nsp-junctions, including those examined in this manuscript. While polyprotein processing is conserved, the quantitative details of processing should not be assumed to transfer directly, even though the protease and its consensus motif are conserved. Despite these limitations, we provide a framework for studying coronavirus polyprotein processing (and viral polyprotein processing more broadly) that combines defined genotype-to-phenotype changes with direct measurement of cleavage events rather than inferring them and links these to antisense and sense RNA synthesis.

## Credit statements

Conceptualisation: EE, RPR, LXN, ME, Data Curation: ME, RPR, LXN, IDB, HSC, Formal Analysis: ME, RPR, LXN, IDB, Funding Acquisition: EE, Investigation: ME, RPR, LXN, IDB, HSC, Methodology: ME, RPR, LXN, IDB, FJTB, Project Administration: ME, RPR, LXN, IDB, EE, Resources, Software: RPR, LXN, IDB, Supervision: EE, Validation: ME, RPR, LXN, IDB, Visualization: RPR, LXN, IDB, Writing – Original Draft: ME, RPR, LXN, and EE, Writing – Review & Editing: ME, RPR, LXN, IDB, ADD, EE. All authors approved the final draft.

