## Supplementary Figures for "Polyprotein processing defines a window of protease dependence and strand-specificity in coronavirus replication"

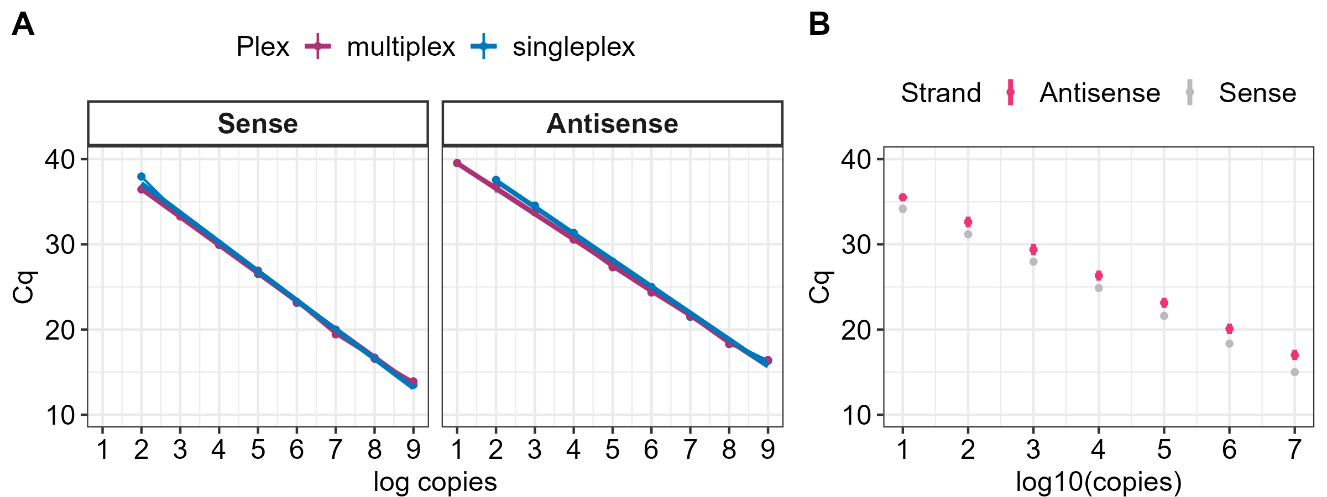

Supplementary Figure 1 – **A)** Standards were generated by in vitro transcription (IVT), and 10^12^ copies per 2 μL were added to cDNA synthesis reactions with the addition of either the primer for the corresponding strand only (singleplex), primers for both strands (multiplex). The cDNA was then serially diluted ten-fold in a yeast RNA background, and strand-specific probe-based qPCR assays were employed. **B)**  Standard curves from 10 independent assays. Graph shows mean and SEM of n = 10.

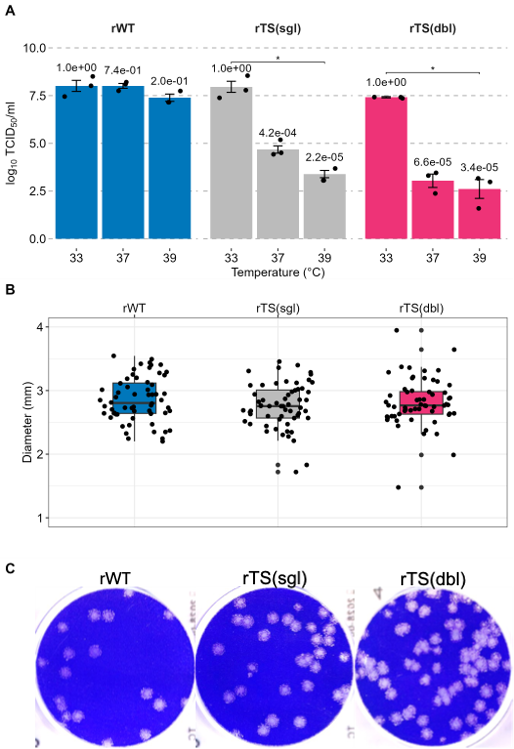

**Supplementary Figure 2 – A)**  rMHV containing nsp5:F219L shows a reduced efficiency of plating (EOP). The titre of the indicated rMHV was determined by TCID_50_  assay on 17Cl1 cells at 33 °C, 37 °C and 39 °C. The graph shows the mean and standard deviation of n = 3 biological replicates. EOP was determined using the formula EOP = (Titre at X°C / Titre at 33 °C) and is indicated above the bar. Statistical testing was performed using Dunn’s test, with significance of p < 0.05, denoted by *. **B & C)** rTS and rWT MHV form plaques of comparable size at 33 °C. Confluent monolayers of 17Cl1 cells were infected with serial dilutions of the indicated virus and plaques allowed to form at 33 °C under semisolid overlay for 48 hrs. Plaques were visualised using crystal violet. Representative wells of each virus are shown. The diameter of plaques formed by each virus was determined by measuring 20 plaques of n = 3 biological replicates using Fijii. Statistical analysis was performed using  Student’s t-test; no statistical significance was observed.

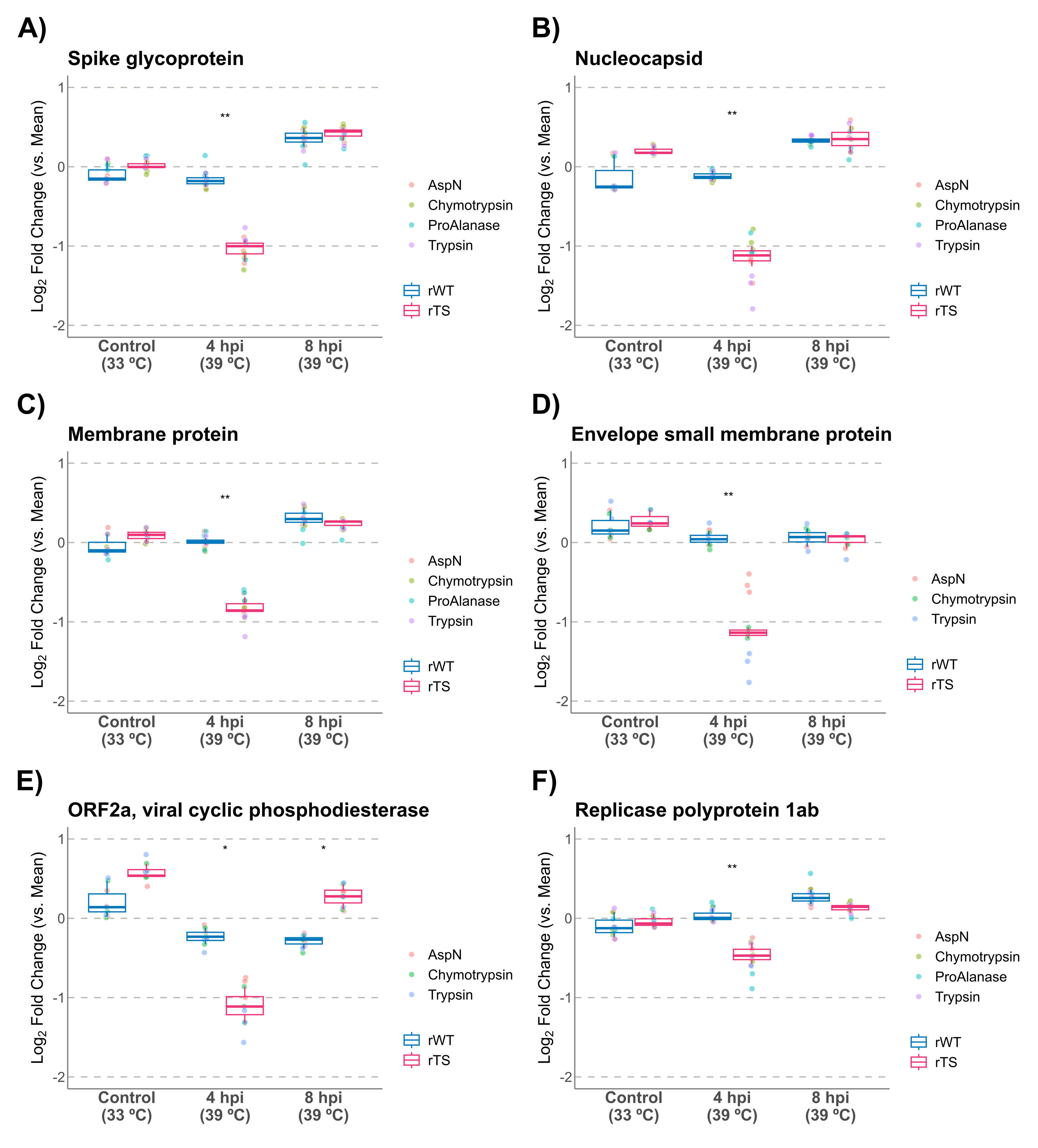

**Supplementary Figure 3 - Relative quantification of viral proteins upon temperature shift**. Relative changes in the abundance of structural **(A-D)**, accessory **(E)** proteins and the viral polyprotein **(F)** determined by LC-MS. Early temperature shift (4 hpi) in rTS cultures significantly decreased the production of all viral proteins compared to rWT. Notably, the reduction in pp1ab is more subtle compared to structural proteins and ORF2a (log_2_FC = -0.5 vs log2FC –1.0, respectively). Levels of structural proteins and pp1ab remained unaffected after a late (8 hpi) temperature shift, whereas ORF2a showed higher levels in rTS compared to rWT. * denotes t-test p-value ≤ 0.05 and ns t-test p-value > 0.05. log_2_FC values from independent protease preparations were treated as technical replicates and consolidated as the median log_2_FC across three independent infection experiments (n = 3 biological replicates).

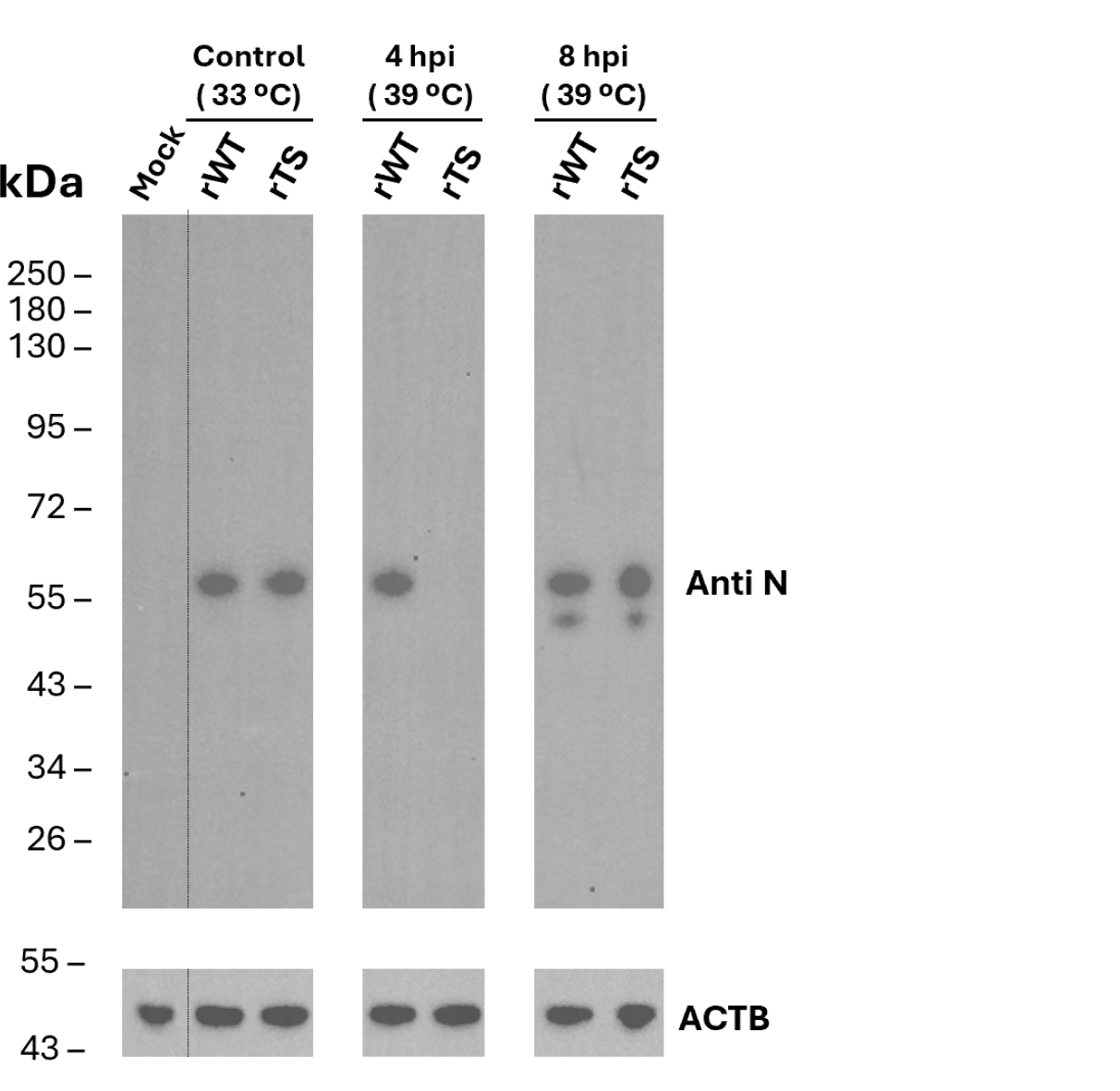

**Supplementary Figure 4 - Levels of nucleocapsid protein in early and late infection in response to temperature shift.** Immunoblot showing that levels of nucleocapsid protein are diminished in 17Cl1 cells infected with rTS MHV only when temperature shift is performed early (4 hpi) in infection. Reducing SDS-PAGE (Bis-Tris 4-12%) loaded with 1.25 µg total protein per lane. PVDF membrane (0.45 µm) probed with anti MHV-JHM nucleocapsid antibody (MABF2751; Sigma Aldrich), dilution 1:1000; HRP-conjugated anti-mouse IgG (7076, Cell Signalling), dilution 1:2000. Anti actin beta (37005; Cell Signalling), dilution 1:1000 ; HRP-conjugated anti-mouse IgG (7076, Cell Signalling), dilution 1:2000.

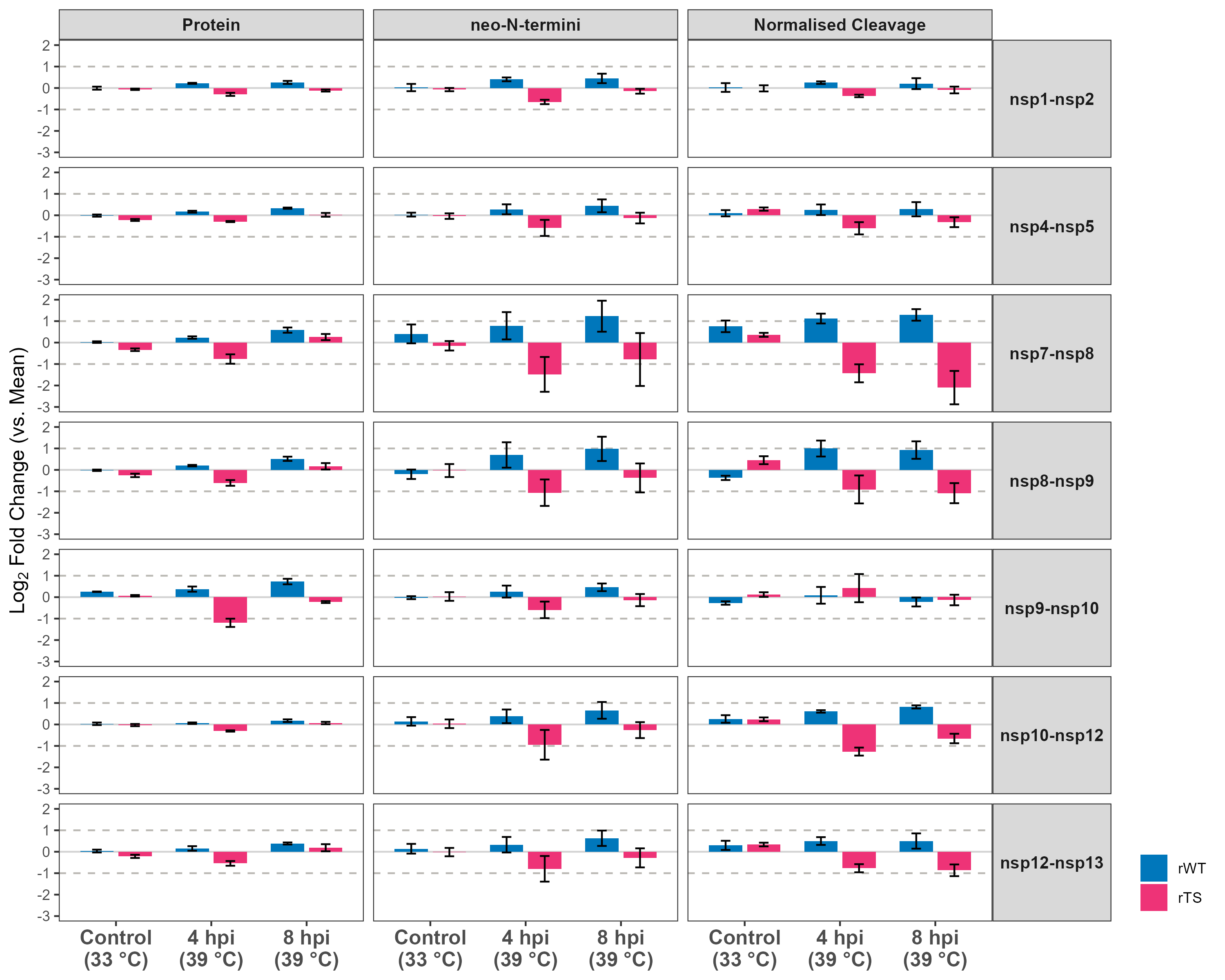

**Supplementary Figure 5 - Relative quantification of individual non-structural proteins and cleaved neo-N-termini**. Relative changes of nsp in unenriched total proteome samples calculated using the median abundance of internal peptides (i.e N-terminally derived sequences excluded) mapped to each nsp, as a proxy for global nsp protein abundance (left). Changes in the abundance of cleaved neo-N-termini measured in the N-terminal enriched fraction are indicated in the middle. Lastly, neo-N-termini to nsp normalised abundances were calculated to evaluate differential cleavage of nsp junction (right). log_2_-fold change (FC) values from independent protease preparations were treated as technical replicates and consolidated as the median log_2_FC across three independent infection experiments (n = 3 biological replicates).

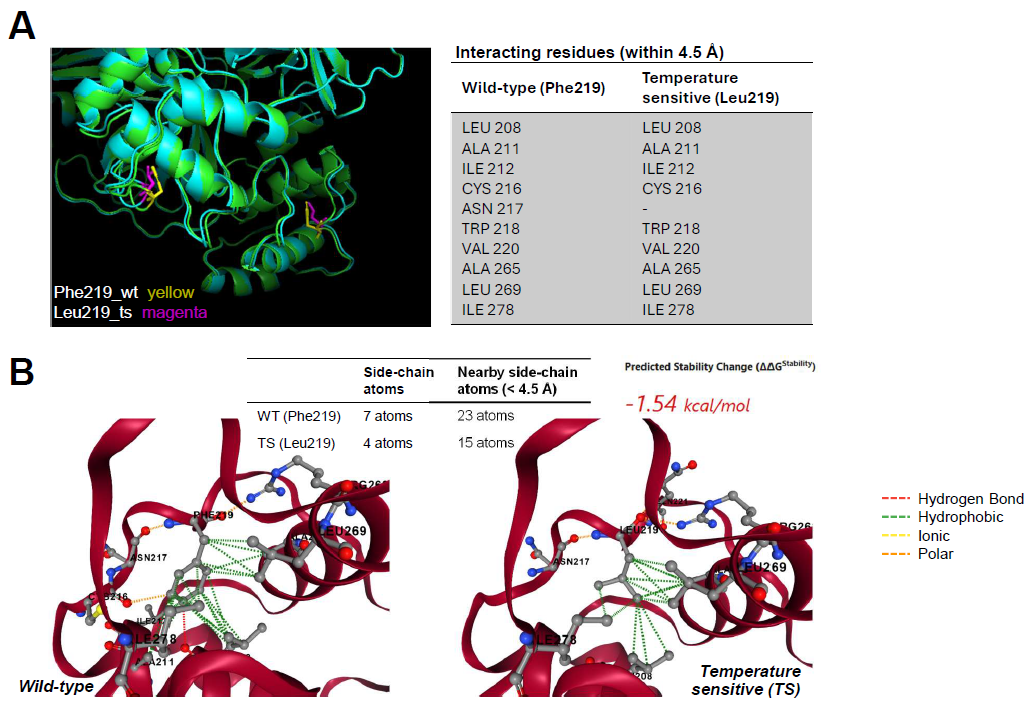

**Supplementary Figure 6 - Structural modelling of local interactions of residue 219 in the wild-type and temperature sensitive nsp5**. AlphaFold structures aligned by PyMOL (RMSD = 0.286 Å), with wild-type Phe219 and mutant Leu219 highlighted in yellow and magenta, respectively (left), and amino acids within 4.5 Å of their side chain (right) (A). DynaMut2 predicted a reduced protein thermostability by ΔΔG = −1.54 kcal/mol after Phe to Leu substitution, leading to a reduction from 7 to 4 atoms in the amino acid side chain, the loss of 6 possible interacting atoms (within 4.5 Å) and the local hydrophobic interaction network surrounding residue 219 (B). 3D structures of nsp5 and nsp5:F219L homodimers were predicted using AlphaFold 3 46 and analysed with DynaMut2 47 for assessing changes in stability and flexibility upon the single-point mutation associated with the temperature-sensitive phenotype. Analysis of interactions of F219 (wild type, WT) and L219 (TS) sidechains were performed with PyMOL (The PyMOL Molecular Graphics System, Version 3.1.0, Schrödinger, LLC.).
