## Supplementary Tables for "Polyprotein processing defines a window of protease dependence and strand-specificity in coronavirus replication"

Supplementary Table 1 - Gene synthesis.

| Name | nt position (to AY700211) | Notes | Sequence (5’ -> 3’) |
| --- | --- | --- | --- |
| Fragment 1 | NA – 900 or -87 - 900 | F1newF  pYES1L_vector  T7 RNA polymerase promoter | CGCTAGGGATAACAGGGTAATATAGAACCCGAACGACCGAGCGCAGCGGCGGCCGCGCTGATACCGCCGCTAATACGACTCACTATAgtataagagtgattggcgtccgtacgtaccctctcaactctaaaactcttgtagtttaaatctaatctaaactttataaacggcacttcctgcgtgtccatgcccgcgggcctggtcttgtcatagtgctgacatttgtagttccttgactttcgttctctgccagtgacgtgtccattcggcgccagcagcccacccataggttgcataatggcaaagatgggcaaatacggtctcggcttcaaatgggccccagaatttccatggatgcttccgaacgcatcggagaagttgggtaaccctgagaggtcagaggaggatgggttttgcccctctgctgcgcaagaaccgaaagttaaaggaaaaactttggttaatcacgtgagggtgaattgtagccggcttccagctttggaatgctgtgttcagtctgccataatccgtgatatttttgtagatgaggatccccagaaggtggaggcctcaactatgatggcattgcagttcggtagtgccgtcttggttaagccatccaagcgcttgtctattcaggcatggactaatttgggtgtgcttcccaaaacagctgccatggggttgttcaagcgcgtctgcctgtgtaacaccagggagtgctcttgtgacgcccacgtggcctttcacctttttacggtccaacccgatggtgtatgcctgggtaatggccgttttataggctggttcgttccagtcacagccataccggagtatgcgaagcagtggttgcaaccctggtccatccttcttcgtaagggtggtaacaaagggtctgtgacatccggccacttccgccgcgctgttaccatgcctgtgtatgactttaatgtagaggatgcttgtgaggaggttcatcttaacccg |
| Fragment 9 | 30729 – NA or  30729 - +310 | For9  Encoded polyA  HDV ribozyme  T7 RNAP terminator  F11newR  pYES1L_vector | ggtgcagttagatttgatagtactctacctggttttgagactatcatgaaagtgttgaatgagaatttgaatgcctaccagaaggatggtggtgcagatgtggtgagcccaaagccccaaagaaaagggcgtagacaggctcaggaaaagaaagatgaagtagataatgtaagcgttgcaaagcccaaaagctctgtgcagcgaaatgtaagtagagaattaaccccagaggatagaagtctgttggctcagatccttgatgatggcgtagtgccagatgggttagaagatgactctaatgtgtaaagagaatgaatcctatgtcggcgctcggtggtaacccctcgcgagaaagtcgggataggacactctctatcagaatggatgtcttgctgtcataacagatagagaaggttgtggcagaccctgtatcaattagttgaaagagattgcaaaatagagaatgtgtgagagaagttagcaaggtcctacgtctaaccataagaacggcgataggcgccccctgggaagagctcacatcagggtactattcctgcaatgccctagtaaatgaatgaagttgatcatggccaattggaagaatcacAAAAAAAAAAAAAAAAAAAAAAAAAAAAAAAAAAGGCCGGCATGGTCCCAGCCTCCTCGCTGGCGCCGGCTGGGCAACATTCCGAGGGGACCGTCCCCTCGGTAATGGCGAATGGGACCGGATCCGTCGACAGCTTCTTTCAGGAAAAAAACTAACAGATATCATGGATATGCTAGGaagcttTCTTTCAGCAAAAAACCCCTCAAGACCCGTTTAGAGGCCCCAAGGGGTTATGCTAGGCCTCGCCGCAGTTAATTAAAGTCAGTGAGCGAGGAAGCGCGTAACTATAACGGTCCTAAGGTAGCGAATC |

Supplementary Table 2 - DNA fragments generated by PCR for TAR assembly.

| Fragment Name | Fragment start | Fragment end | Fragment length | Primer Name |
| --- | --- | --- | --- | --- |
|  | Relative to AY700211 | |  |  |
| 1 | -87 | 900 | 987 | F1newF |
| 1 | -87 | 900 | 987 | Rev_1 |
| 2 | 842 | 4862 | 4021 | For_2 |
| 2 | 842 | 4862 | 4021 | Rev_2 |
| 3 | 4798 | 9399 | 4602 | For_3 |
| 3 | 4798 | 9399 | 4602 | Rev_3 |
| 4-wt | 9324 | 12407 | 3084 | For_4 |
| 4-wt | 9324 | 12407 | 3084 | Rev_4 |
| 4-UC | 9324 | 12407 | 3084 | For_4 |
| 4-UC | 9324 | 12407 | 3084 | Rev_4 |
| 4-CUG | 9324 | 12407 | 3084 | For_4 |
| 4-CUG | 9324 | 12407 | 3084 | Rev_4 |
| 5 | 12329 | 17279 | 4951 | For_5 |
| 5 | 12329 | 17279 | 4951 | Rev_5 |
| 6 | 17209 | 22135 | 4927 | For_6 |
| 6 | 17209 | 22135 | 4927 | Rev_6 |
| 7 | 22078 | 26951 | 4874 | For_7 |
| 7 | 22078 | 26951 | 4874 | Rev_7 |
| 8 | 26889 | 30791 | 3903 | For_8 |
| 8 | 26889 | 30791 | 3903 | Rev_8 |
| 9 | 30729 | +310 | 917 | For_9 |
| 9 | 30729 | +310 | 917 | F11newR |
| partial_4-UC_1 | 9324 | 10880 | 1557 | For_4 |
| partial_4-UC_1 | 9324 | 10880 | 1557 | nsp5:UC_Rev |
| partial_4-UC_2 | 10851 | 12407 | 1557 | nsp5:UC_For |
| partial_4-UC_2 | 10851 | 12407 | 1557 | Rev_4 |
| partial_4-CUG_1 | 9324 | 10880 | 1557 | For_4 |
| partial_4-CUG_1 | 9324 | 10880 | 1557 | nsp5:F219L_Rev |
| partial_4-CTG_2 | 10851 | 12407 | 1557 | nsp5:F219L_For |
| partial_4-CTG_2 | 10851 | 12407 | 1557 | Rev_4 |

Supplementary Table 3 - Primer sequences.

| Name | 3’ primer nt position (to AY700211) | Notes | Sequence (5’ -> 3’) |
| --- | --- | --- | --- |
| F1newF | NA | Cloning oligo | CGCTAGGGATAACAGGGTAATATAGAAC |
| For_2 | 871 | Cloning oligo | ccatgcctgtgtatgactttaatgtagagg |
| Rev_1 | 874 | Cloning oligo | cgggttaagatgaacctcctcacaagc |
| For_3 | 4829 | Cloning oligo | cgacatgatatacaattggatgatgatgctcg |
| Rev_2 | 4839 | Cloning oligo | ggcagacagtccatattagcctgc |
| For_4 | 9350 | Cloning oligo | cgaagtggttagtgaaggcattgtgcg |
| Rev_3 | 9372 | Cloning oligo | ctcacataaaccaaccctgcagtaggtc |
| For_5 | 12351 | Cloning oligo | gcggctctgccaatcaacagcag |
| Rev_4 | 12382 | Cloning oligo | ctgtcgcgctcatatgctgacttagc |
| For_6 | 17234 | Cloning oligo | ctggtactggtaagtcccatctagcc |
| Rev_5 | 17257 | Cloning oligo | ggtatacaccacgcgcgctgtac |
| For_7 | 22110 | Cloning oligo | catgaagatattgttgaaattctccgcagaagg |
| Rev_6 | 22112 | Cloning oligo | gtctggattgatctgccgtgcaac |
| For_8 | 26916 | Cloning oligo | ggtttgatgcaaccaattctgctttagg |
| Rev_7 | 26923 | Cloning oligo | cttcagcatttgcattaacaacggactgg |
| For_9 | 30760 | Cloning oligo | ggtgcagttagatttgatagtactctacctgg |
| Rev_8 | 30759 | Cloning oligo | ctcattcaacactttcatgatagtctcaaaacc |
| F11newR | NA | Cloning oligo | GATTCGCTACCTTAGGACCGTTATAG |
| nsp5:UC_Rev | 10840 | Cloning oligo | ctatcactttgcacaaGccagttgcatctgttaaaaatagc |
| nsp5:UC_For | 10894 | Cloning oligo | cagatgcaactggCttgtgcaaagtgatagttgttccctggagg |
| nsp5:F219L_Rev | 10837 | Cloning oligo | ctatcactttgcacCAGccagttgcatctgttaaaaatagcagc |
| nsp5:F219L_For | 10894 | Cloning oligo | cagatgcaactggCTGgtgcaaagtgatagttgttccctggagg |

Supplementary Table 4: Sense and antisense templates produced by Genscript. Bold represents the T7 promoter and terminator sequences

| Name | Position | Sequence |
| --- | --- | --- |
| MHV_pos_std | **595-768** | **TAA TAC GAC TCA CTA TA**g ggt tgt tca agc gcg tct gcc tgt gta aca cca ggg agt gct ctt gtg acg ccc acg tgg cct ttc acc ttt tta cgg tcc aac ccg atg gtg tat gcc tgg gta atg gcc gtt tta tag gct ggt tcg ttc cag tca cag cca tac cgg agt atg cga agc agt ggt tgc a**TC TTT CAG CAA AAA ACC CCT CAA GAC CCG TTT AGA GGC CCC AAG GGG TTA TGC TAG G** |
| MHV_neg_std | **21122-21303** | **TAA TAC GAC TCA CTA TA**g gta agt aaa gaa tcc atc ttt act cac gtt gta ctc ccc aat gtt ctt agt aag agg gtc gta cat atc aga aat tat cag atc cca ctg aca atc aaa ggg taa ggt tat aca att tcc ata ata tga ggc gac act gtc act cac aaa tgg att cac atc att atc tac aag aat act t**TC TTT CAG CAA AAA ACC CCT CAA GAC CCG TTT AGA GGC CCC AAG GGG TTA TGC TAG G** |

Supplementary Table 5: Reverse transcription primers used in strand-specific qPCR targeting the sense, antisense and housekeeping gene.

| Primer | Sequence (5’ > 3’) |
| --- | --- |
| Pos strand RT primer (744-Tag5-Rev) | **CTG GAG TCG TAG ATC CTA CCG C**cg gta tgg ctg tga ctg gaa |
| (-)RNA REV Primer (21150-reverse) | **GGC CGT CAT GGT GGC GAA TAA** cca ttt gtg agt gac agt gtc g |

Supplementary Table 6: Primers and probe sequences used in strand-specific qPCR. Non viral tag sequences from Barnard et al.

| Primer | Sequence (5’-3’) | qPCR multiplex(nM) |
| --- | --- | --- |
| (+)RNA FOR primer  626-forward | CCA GGG AGT GCT CTT GTG AC | 75 |
| (+)RNA REV primer (Tag5) | CTG GAG TCG TAG ATC CTA CCG C | 75 |
| (+)RNA probe(Cy5) | CCC GAT GGT GTA TGC CTG GGT A | 75 |
| (-)RNA FOR Primer (ZVtag) | GGC CGT CAT GGT GGC GAA TAA | 600 |
| (-)MHV_rev | TCA CGT TGT ACT CCC CAA TGT T | 600 |
| (-)MHV_Probe_FAM | ACC CTT TGA TTG TCA GTG GGA TCT GA | 600 |
